# Distinct transcriptional profiles of dorsal and ventral prefrontal projections to thalamus and striatum

**DOI:** 10.64898/2026.12.10.773020

**Authors:** Xin Ding, Trevor C. Butler, Stephanie Guerrero, Jon M. Resch, Nandakumar S. Narayanan

**Affiliations:** Department of Neurology, University of Iowa; Department of Pharmacology and Neuroscience, University of Iowa; Center for Healthy Aging, Stony Brook University; Aligning Science Across Parkinson’s (ASAP) Collaborative Research Network, Chevy Chase, MD, 20815

**Keywords:** Prefrontal projection, dorsal–ventral organization, Single-nucleus RNA-seq

## Abstract

The prefrontal cortex (PFC) is organized across dorsal–ventral axis, layers, and projection targets. These organizational features interact to generate the structural and functional heterogeneity of prefrontal networks. Projection-defined neuronal populations exhibit specialized functional properties and distinct transcriptional profiles. However, it is unclear how projection-defined populations differ between dorsal and ventral regions of the PFC. Here, we investigated dorsal-ventral transcriptional variation within two PFC projection populations to mediodorsal thalamus (PFC–MD) and the dorsomedial striatum (PFC–DMS) leveraging projection-specific labelling and single-nucleus RNA sequencing. We found both substantial transcriptional overlap and systematic variation along the dorsal and ventral axis. Laminar organization further revealed projection-specific patterns of dorsal-ventral variation, with differences in layer composition observed among PFC-DMS neurons but not among PFC-MD neurons. Several candidate genes exhibited dorsal-ventral expression biases, including dorsal-biased *Slc24a2* in PFC-MD, dorsal-biased *Cux2* in PFC-DMS, and ventral-biased Cntnap5a in both populations. These results characterize the transcriptional heterogeneity of dorsal-ventral organizations within different PFC projection populations.

## INTRODUCTION

The prefrontal cortex (PFC) supports control of complex cognitive behavior(Miller and Cohen 2001; Koechlin et al. 2003; Euston et al. 2012) and is affected by human diseases such as schizophrenia, Parkinson’s disease, and dementia(Seeley et al. 2009; Xu et al. 2019). The PFC is hierarchically organized across multiple anatomical and circuit dimensions, including the dorsal–ventral axis, cortical layers, and projection targets (Gabbott et al. 2005; Badre and D’Esposito 2007; Harris and Shepherd 2015; Bastos et al. 2018; Badre and Nee 2018; Dixon et al. 2018; Laubach et al. 2018; Anastasiades and Carter 2021). Among these dimensions, projection-defined neuronal populations provide a key framework in understanding PFC heterogeneity because neurons sharing a common downstream target can be studied within constrained output pathways( Alexander et al. 1986; Gabbott et al. 2005; de Kloet et al. 2021; Anastasiades and Carter 2021). Distinct PFC projection pathways exhibit specialized functional properties and segregate behavioral functions(Otis et al. 2017; de Kloet et al. 2021). Previous work by our group and others has highlighted functional heterogeneity among projection-defined PFC neurons(Otis et al. 2017; Bolkan et al. 2017; de Kloet et al. 2021), including distinct ramping dynamics in PFC–MD and PFC–DMS pathways during interval timing (Ding et al. 2026).

Previous studies have revealed heterogeneity in the transcriptional identities and functional properties of PFC projection neurons, suggesting a complex relationship between transcriptional profiles, projection target and neuronal function(Lui et al. 2021; Xu et al. 2024). Projection-defined PFC neurons can be further organized along other anatomical dimensions, including cortical layers and the dorsal–ventral axis (Gabbott et al. 2005; Dembrow and Johnston 2014; Harris and Shepherd 2015; Gongwer et al. 2023). Although dorsal–ventral organization demonstrates functional differences and systematic variation across the PFC(Heidbreder and Groenewegen 2003; Lui et al. 2021), whether such suborganization persists within individual projections is unclear.

We investigated this question by comparing transcriptional profiles of dorsal and ventral prefrontal neurons projecting to MD and DMS. We combined retrograde projection-specific labeling with single-nucleus RNA sequencing to characterize dorsal and ventral transcriptional profiles within each projection-defined population. We report three main results: 1) dorsal and ventral PFC-DMS and PFC-MD projection neurons showed substantial transcriptional overlap alongside regional variation in gene expression, 2) laminar composition differed between dorsal and ventral PFC-DMS neurons but was largely similar in PFC-MD neurons, and 3) projection-defined populations exhibited preferential enrichment of distinct genes such as the dorsal-biased *Slc24a2* in PFC-MD, dorsal-biased *Cux2* in PFC-DMS and ventral-biased expression of *Cntnap5a* in both PFC-DMS and PFC-MD neurons. This study provides new information in understanding transcriptional organization within PFC circuits, which may contribute to new diagnostic or therapeutic tools for human disease.

## METHODS

The single-nucleus RNA-sequencing dataset used in this study was generated as part of a larger project; some data were reported previously in a separate publication that addressed distinct scientific questions(Ding et al. 2026). All analyses presented here are new and were performed specifically to investigate dorsal–ventral specialization within projection-defined PFC pathways.

### Rodents

A total of 42 heterozygous H2B-TRAP mice were generated by crossing H2B mice (Dr. Jon Resch’s laboratory at the University of Iowa, Jax #029789)(Roh et al. 2017) with C57BL/6J mice from The Jackson Laboratory. All procedures were approved by the Institutional Animal Care and Use Committee (IACUC) at the University of Iowa and performed in accordance with applicable guidelines and regulations, Protocol #3052039.

**Table 1:** Mice used in this study.

|  | **Dorsal** |  | **Ventral** |  |
|---|---|---|---|---|
| **PFC-MD** | 7 Female | 5 Male | 5 Female | 5 Male |
| **PFC-DMS** | 6 Female | 4 Male | 5 Female | 5 Male |

### Viral vectors

We used pENN.AAV.hSyn.Cre.WPRE.hGH (Addgene, 105553-AAVrg) for retrograde tracing.

### Surgical Procedures

To selectively label prefrontal cortical neurons projecting to subcortical targets, H2B-TRAP mice were injected with retrograde AAV-Cre into either the dorsomedial striatum (DMS) or the mediodorsal thalamus (MD). Animals were anesthetized using isoflurane (1.5–4.0%) administered at 120 mL/min (SomnoSuite, Kent Scientific) and placed in a stereotaxic apparatus on a temperature-controlled heating pad. After exposing the skull, craniotomies were performed over the target coordinates. For DMS-targeted cohorts, bilateral injections were made at AP +0.5 mm, ML ±1.4 mm, DV –2.7 mm (0.5 µL per site). For MD-targeted cohorts, injections were delivered at AP –1.5 mm, ML ±1.63 mm, DV –3.8 mm, using a 20° lateral approach (0.5 µL per site). Viral infusion was performed at 0.05 µL/min over 10 minutes using a Legato 130 syringe pump (kd Scientific), followed by a 10-minute waiting period before needle withdrawal to minimize backflow.

### Tissue Collection and Microdissection

Two weeks after viral injection, mice were euthanized by rapid decapitation directly following removal from their home cage to minimize transcriptional artifacts associated with stress or prolonged anesthesia exposure. Brains were rapidly extracted and briefly immersed (∼1 min) in ice-cold slushed DMEM/F12 (1:1; Thermo Fisher Scientific). Coronal sections containing the prefrontal cortex (PFC) were cut using a chilled 1-mm stainless steel brain matrix (Stoelting) and immediately transferred to RNAprotect solution (QIAGEN). The fluorescently labeled dorsal and ventral PFC regions were then microdissected separately under a stereomicroscope (Nikon SMZ800N) using a 1-mm Heath curette (Roboz Surgical Instrument Co.). The PFC was approximately divided into dorsal and ventral halves according to the Allen Mouse Brain Common Coordinate Framework(Wang et al. 2020). The dorsal portion included the anterior cingulate cortex and half of the prelimbic cortex, whereas the ventral portion included the infralimbic cortex and half portion of the prelimbic cortex. Dorsal and ventral PFC samples within each projection were collected from independent cohorts of mice. Tissues from mice within the same experimental group were pooled together, with the number of mice shown above. A total of 8 biological samples were generated. Dissected samples were incubated in RNAprotect overnight at 4°C before removal and long-term storage at –80°C.

### Nuclei Isolation, Sorting, and snRNA-seq Library Preparation

Frozen tissue samples were processed to generate single-nucleus suspensions. mCherry-positive nuclei, corresponding to retrogradely labeled projection-defined neurons, were isolated via fluorescence-activated nuclei sorting (FANS) on a CYTEK Aurora™ cell sorter equipped with a 70-µm nozzle, in collaboration with the University of Iowa Flow Cytometry Facility. Subsequent nuclei processing and Chromium Next GEM library preparation followed previously established protocols (Schwalbe et al. 2024) with minor modifications. Libraries were sequenced on an Illumina NovaSeq 6000 platform at the University of Iowa Institute of Human Genetics Genomics Division, targeting approximately 20,000 reads per nucleus. Raw sequencing reads were demultiplexed and aligned to the mm10-2020-A mouse reference genome using Cell Ranger (v7.2.0). To further improve data quality, outputs were processed using CellBender (v0.2.0) remove-background to reduce ambient RNA contamination and barcode swapping artifacts. Across two sequencing runs, four samples per run were processed, capturing dorsal and ventral PFC populations projecting to either DMS or MD from both male and female mice.

### Single-nucleus RNA data analysis

For snRNA-seq analyses, count matrices from each sequencing run were loaded into Seurat object (version 5.5.1) in R (version 4.5.1). Quality control was performed for each run prior to downstream analysis. Nuclei failing any of the following criteria were excluded: more than 250 detected genes (nFeature), more than 500 unique identifiers (nCount), less than 10% mitochondrial gene expression (percent.mt), or log10(nFeature/nCount) > 0.8. In addition, genes with zero read across all nuclei were removed, and genes detected in fewer than 10 nuclei were excluded to improve computational efficiency.

Following quality control, sample-level Seurat objects were merged separately for each projection pathway (PFC-MD and PFC-DMS). Each projection-defined group was analyzed independently using the standard Seurat analysis pipeline. Data were normalized using the SCTransform function (vst.flavor = "v2") with regression of mitochondrial gene expressions, which normalized raw counts and identified the top 3,000 variable features. To correct for batch effects across sequencing runs, we applied the Seurat IntegrateLayers() function using reciprocal principal component analysis (RPCA)-based integration across the four samples within each projection-defined dataset(Hao et al. 2024). After integration, the FindNeighbors(), FindClusters(), and RunUMAP() functions in Seurat were used with default parameters to perform clustering and dimensionality reduction for visualization.

Clusters were analyzed for the expression of known cell-type marker genes. Non-neuronal populations, such as astrocytes and oligodendrocytes, were excluded based on marker expression. The remaining neurons were reprocessed using SCTransform and RPCA-based integration. The first 30 dimensions were used for clustering with resolution of 0.5 and for UMAP visualization. Marker genes for each cluster were identified using Wilcoxon rank sum tests in Seurat FindAllMarkers. Only positively enriched genes with a log-fold-change threshold of 0.2 were considered. Clusters were annotated with representative marker genes.

The proportion of neurons in each cluster was calculated separately for dorsal and ventral populations within each PFC-MD or PFC-DMS dataset. Cluster composition was expressed as the number of neurons in each cluster divided by the total number of neurons within dorsal or ventral population. Dorsal-ventral differences in cluster composition were quantified as the log2 ratio of cluster proportions between dorsal and ventral populations.

Layer-associated module scores were calculated separately within each projection-specific dataset using layer marker genes. Each neuron was assigned to the layer with the highest module score. These assignments reflect relative transcriptional layer programs rather than absolute anatomical layer boundaries. Layer composition was calculated for dorsal and ventral populations and for each cluster. The expression of layer markers was visualized across dorsal and ventral populations and individual clusters.

Differential gene expressions between dorsal and ventral populations were analyzed separately within each projection dataset. Raw RNA counts were summed across neurons within each biological sample (Run_ID) to generate pseudobulk count matrices. Genes with low expression were filtered before normalization. Differential expression analysis was performed using the voom method implemented in the limma R package. Each dorsal and ventral group consisted of 2 biological samples, including one male and one female sample. Sex was included as a covariate in the differential expression model.

To identify genes showing stronger dorsal-ventral bias, we combined pseudobulk differential expression results with the proportion of neurons expressing each gene in the dorsal and ventral populations (Finak et al. 2015; Squair et al. 2021). Candidate genes were classified based on log2 fold change (logFC), Δpct and nominal (unadjusted) P value. The difference in expression prevalence (Δpct) was calculated as the proportion of neurons expressing each gene in the dorsal population minus that in the ventral population. LogFC and nominal P were obtained from the pseudobulk differential expression analysis. Positive and negative logFC values indicate higher expression in the dorsal and ventral population, respectively. To prioritize candidate genes with dorsal-ventral expression bias, we applied four sets of selection criteria. Tier 1 candidates were defined as |logFC| >= log2(1.5), P < 0.05, and |Δpct| >= 0.15. Tier 2 candidates were defined as |logFC| >= log2(1.5), and |Δpct| >= 0.15. Sparse strong-bias were defined as |logFC| >= log2(1.5), P < 0.05, and |Δpct| >= 0.03. Tier3 candidates were defined as |logFC| >= log2(1.5).

To assess transcriptional reproducibility, we analyzed an independent Rbp4+ PFC single-cell RNA sequencing dataset from Lui et al(Lui et al. 2021). Cells from dorsal PFC and ventral PFC were analyzed using the same pseudobulk differential expression and candidate gene classification procedures described above. Candidate genes and dorsal-ventral differences were then compared with those in PFC-MD and PFC-DMS datasets from the present manuscript. Genome-wide concordance of dorsal-ventral bias between datasets was assessed using Spearman’s rank correlation of pseudobulk log2 fold changes. For Tier 1 candidates, directional concordance across datasets was defined as the proportion of genes showing the same dorsal-ventral bias across datasets. Statistics were assessed using a direction-matched permutation test (10,000 permutations) using the transcriptome-wide gene set as the background.

To explore neurotransmitter receptor expression across clusters, we analyzed dopamine, norepinephrine, serotonin, muscarinic acetylcholine, and nicotinic acetylcholine receptor gene sets. Dopaminergic receptors were defined by *Drd1*-*Drd5*; noradrenergic receptors by *Adra1a*, *Adra1b*, *Adra1d*, *Adra2a, Adra2b, Adra2c*, *Adrb1,* and *Adrb3*; muscarinic acetylcholine receptors by *Chrm1*-*Chrm5*; nicotinic acetylcholine receptors by *Chrna2*-*Chrna7* and *Chrnb2*-*Chrnb4*. Serotonergic receptors by *Htr1b*, *Htr1d*, *Htr1f*, *Htr2a*, *Htr2b*, *Htr2c*, *Htr3a*, *Htr3b*, *Htr4*, *Htr5a*, *Htr5b*, *Htr6*, and *Htr7*. For each receptor gene set, expression was averaged across the included genes for each neuron and then summarized across neurons within each cluster and dorsal or ventral population. The percentage of expressing neurons was calculated as the fraction of neurons expressing at least one gene from the corresponding receptor gene set.

## RESULTS

### Dorsal–ventral transcriptional organization of PFC projection neurons

Our goal was to investigate transcriptional differences between dorsal and ventral PFC projection neurons. We selectively labeled PFC-DMS or PFC-MD neurons using H2B-TRAP reporter mice combined with retrograde Cre delivery in different cohorts. The H2B-TRAP reporter mice provide stable, nucleus-localized labeling of Cre-targeted projection neurons, enabling unambiguous identification of each projection population(Roh et al. 2017). We then microdissected dorsal and ventral regions of PFC (including anterior cingulate, prelimbic, and infralimbic regions) and isolated single-nucleus suspensions from PFC tissue. Fluorescence-activated nuclei sorting was then used to purify mCherry-positive neurons projecting to either the MD (22 mice) or the DMS (20 mice; Fig. 1).

**Fig. 1.**
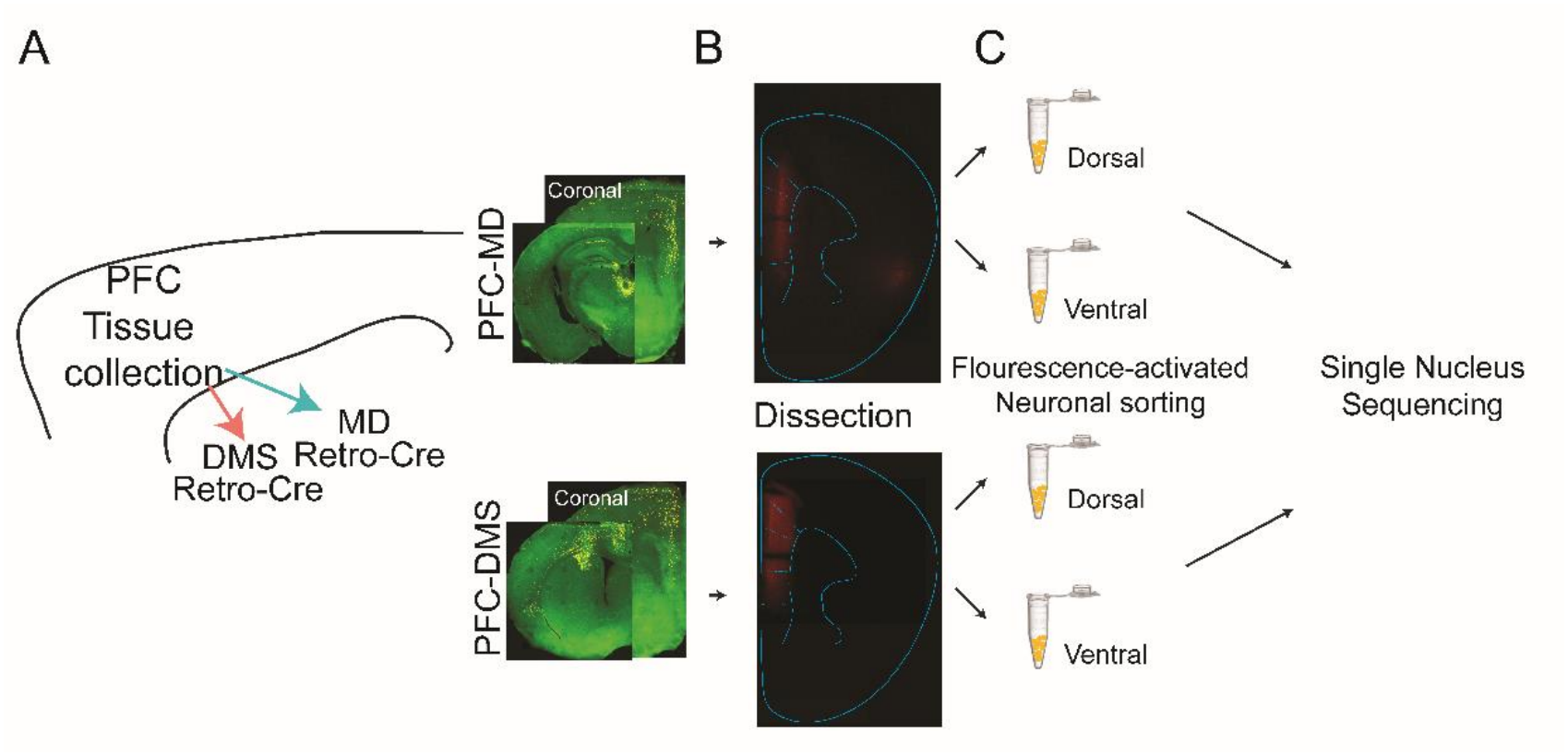
Schematic of experimental design. **(A)** Retrograde Cre viruses were injected into the dorsomedial striatum (DMS) or mediodorsal thalamus (MD) to label PFC-DMS and PFC-MD projection neurons, respectively (PFC-MD: 22 mice, 12 dorsal; PFC-DMS: 20 mice, 10 dorsal). **(B)** Representative coronal images of PFC regions containing mCherry-labeled PFC-MD (top) and PFC-DMS (bottom) projection neurons. The black line indicates the boundary used to define dorsal and ventral PFC tissue for dissection. Dorsal and ventral samples were collected from separate cohorts of mice. **(C)** Fluorescence-based sorting of labeled nuclei followed by single-nucleus RNA sequencing. Each dorsal or ventral group consisted of two biological samples, with each sample pooled from multiple mice.

In the PFC-MD pathway, we identified 16 transcriptionally distinct PFC neuronal clusters (M1-M16), comprising 17,598 dorsal and 11,538 ventral neurons (Fig. 2, A and B). Each of the 16 clusters displayed expression of one or more excitatory neuron markers (Slc17a6, Slc17a7, Camk2a) and exhibited little to no expression of the GABAergic marker Slc32a1 (Fig. S1A). Quality-control metrics, including RNA counts, detected features, and mitochondrial transcript percentage, were examined across transcriptional clusters (Fig. S1B). We first examined the distribution of clusters across the dorsal and ventral area. As shown in Figure 2C, dorsal and ventral PFC-MD neurons exhibited substantial overlap in most clusters. However, several clusters still showed dorsal–ventral biases in their relative abundance. Cluster M3, M10, M6 and M14 preferentially represented in dorsal PFC-MD neurons (log2(p_dMD / p_vMD) ≥ 0.5), whereas M16, M4, M12 and M7 were enriched in ventral neurons (log2(p_dMD / p_vMD) ≤ -0.5) (Fig. 2, D and E).

**Fig. 2.**
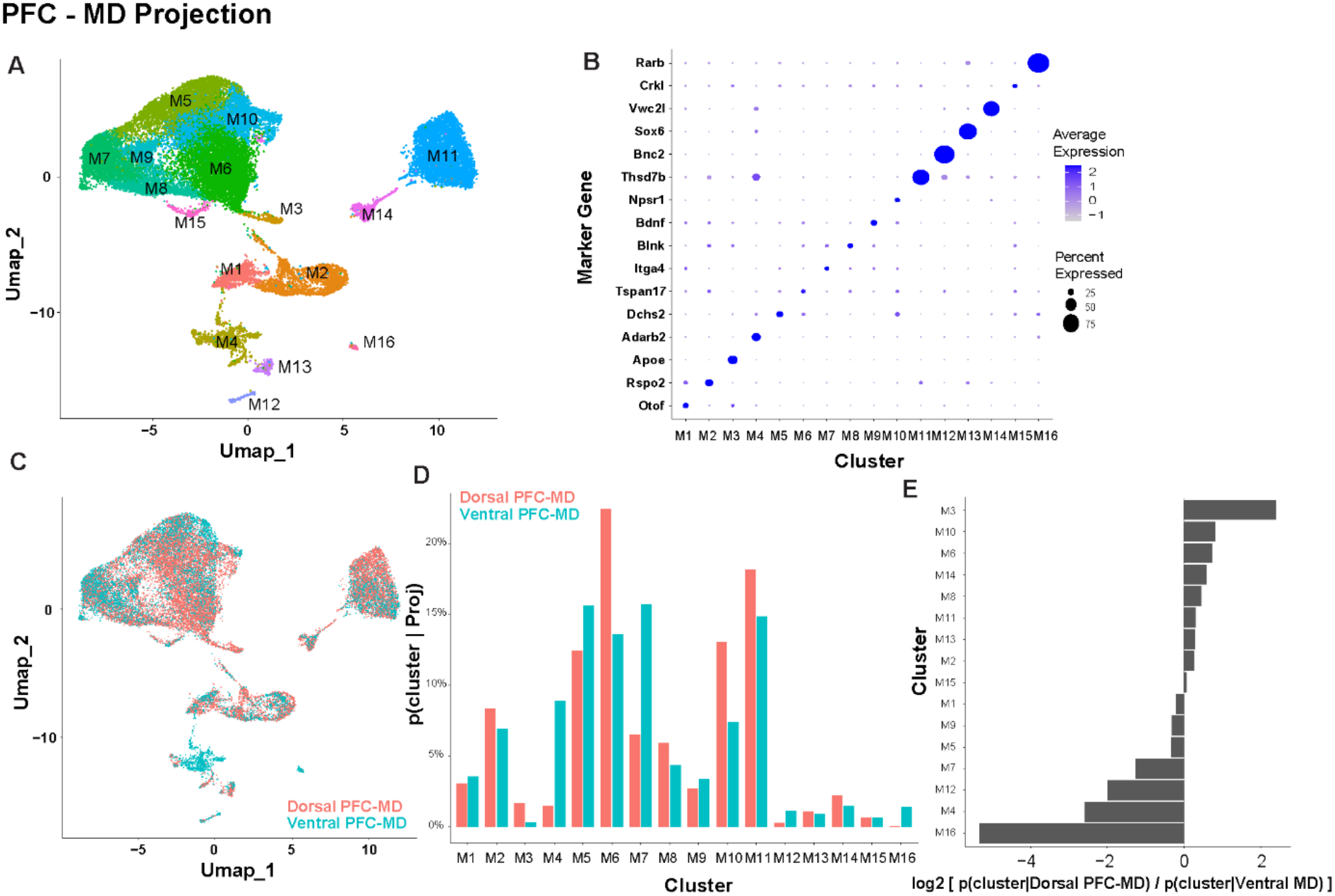
The proportion of dorsal and ventral subpopulations within PFC-MD projection neurons. **(A)** Uniform manifold approximation and projection (UMAP) plot showing 16 transcriptional clusters of PFC-MD projection neurons (M1-M16). **(B)** Dot plot showing marker gene expression across PFC-MD clusters. **(C)** UMAP plot showing the distribution of dorsal (rose) and ventral (aqua) PFC-MD projection neurons across the 16 clusters. **(D)** Proportions of individual clusters within the dorsal (rose) and ventral (aqua) PFC-MD populations. **(E)** Log₂ ratio of cluster proportions between dorsal and ventral PFC-MD populations. Positive and negative values indicate greater representation in dorsal and ventral PFC-MD, respectively.

In the PFC-DMS pathway, transcriptomic profiling delineated 18 distinct neuronal clusters (D1-D18), represented by 15,455 dorsal and 21,122 ventral neurons (Fig. 3, A and B). Transcriptional profiling indicated that all PFC-DMS clusters correspond to excitatory neuron populations, marked by Slc17a6/Slc17a7/Camk2a expression and the absence of appreciable Slc32a1 (Fig. S2A). Quality-control metrics are shown in Fig. S2B. Analysis of cluster composition revealed the dorsal–ventral PFC-DMS subpopulations also had substantial overlap across clusters (Fig. 3, C). Despite this overlap, some clusters showed differences in their dorsal–ventral representation, with clusters D5, D7, and D15 enriched in dorsal neurons (log2(p_dDMS / p_vDMS) ≥ 0.5), whereas D18, D8, D10, D11, D17, and D13 were enriched in ventral neurons (log2(p_dDMS / p_vDMS) ≤ -0.5). Among these, cluster D10 showed a marked ventral bias, while clusters D18, D8, and D11 exhibited strong ventral biases despite their lower abundance (Fig. 3, D and E). Together, these data show that PFC-MD and PFC-DMS neurons exhibited substantial transcriptional overlap along the dorsal–ventral axis, although some variance between dorsal and ventral projections was noted.

**Fig. 3.**
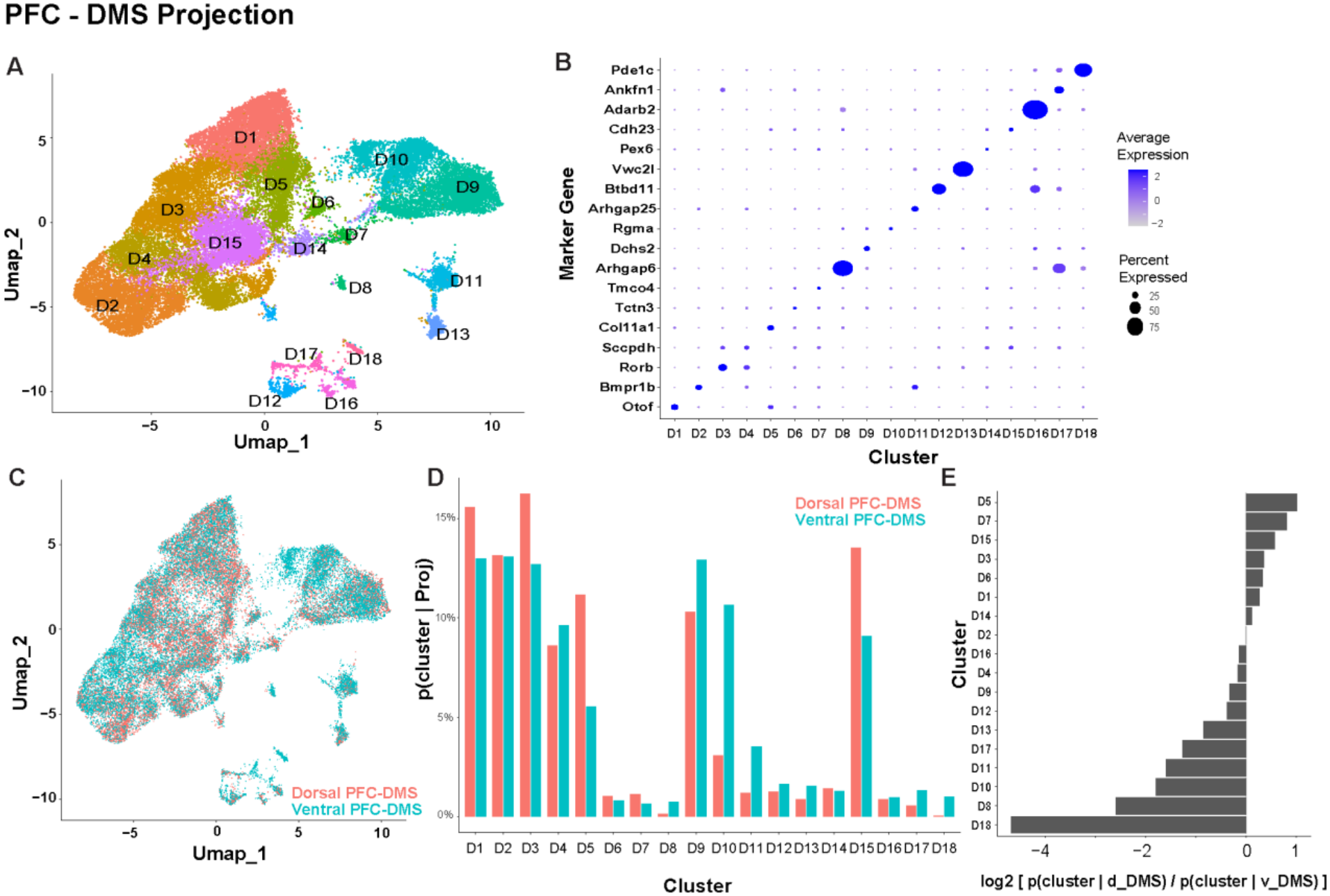
The proportion of dorsal and ventral subpopulations within PFC-DMS projection neurons. **(A)** Uniform manifold approximation and projection (UMAP) plot showing 18 transcriptional clusters of PFC-DMS projection neurons (D1-D18). **(B)** Dot plot showing marker gene expression across PFC-DMS clusters. **(C)** UMAP plot showing the distribution of dorsal (rose) and ventral (aqua) PFC-DMS projection neurons across the 18 clusters. **(D)** Proportions of individual clusters within the dorsal (rose) and ventral (aqua) PFC-DMS populations. **(E)** Log₂ ratio of cluster proportions between dorsal and ventral PFC-DMS populations. Positive and negative values indicate greater representation in dorsal and ventral PFC-DMS, respectively.

### Laminar organization in dorsal and ventral PFC projection neurons

Laminar organization represents another major dimension of PFC organization. To determine whether dorsal–ventral transcriptional variation extends to layer-associated transcriptional programs, we assessed the expression of layer-specific marker genes in dorsal and ventral PFC projection neurons. We computed per-cell layer module scores using putative layer-specific marker genes and assigned each neuron to the laminar category with the highest module score (as detailed in the Methods). Within PFC-MD projections, dorsal and ventral neurons displayed largely comparable laminar profiles, with similar proportions of upper-layer associated identities (Layer II/III: ∼31% vs. ∼30%) and deep-layer associated identities (Layer V/VI: ∼68% vs. ∼69%), indicating little laminar bias (Fig. 4, A). Despite this, individual layer-specific marker genes showed variation in their expression patterns between dorsal and ventral PFC-MD neurons (Fig. 4B). At the cluster level, different clusters showed variations in laminar composition. For example, clusters M1 and M12 showed a relatively high proportion of upper-layer identities and prominent expression of upper-layer markers, *Cux1/2*. Similarly, M5, M7 and M9 contained a larger fraction of Layer V-associated identities, accompanied by prominent expression of the Layer V marker *Bcl11b*. M11 and M16 showed prominent expression of the Layer VI markers *Syt6*, *Tle4* and *Foxp2*, consistent with their predominant assignment to Layer VI identities (Fig. S3).

**Fig. 4.**
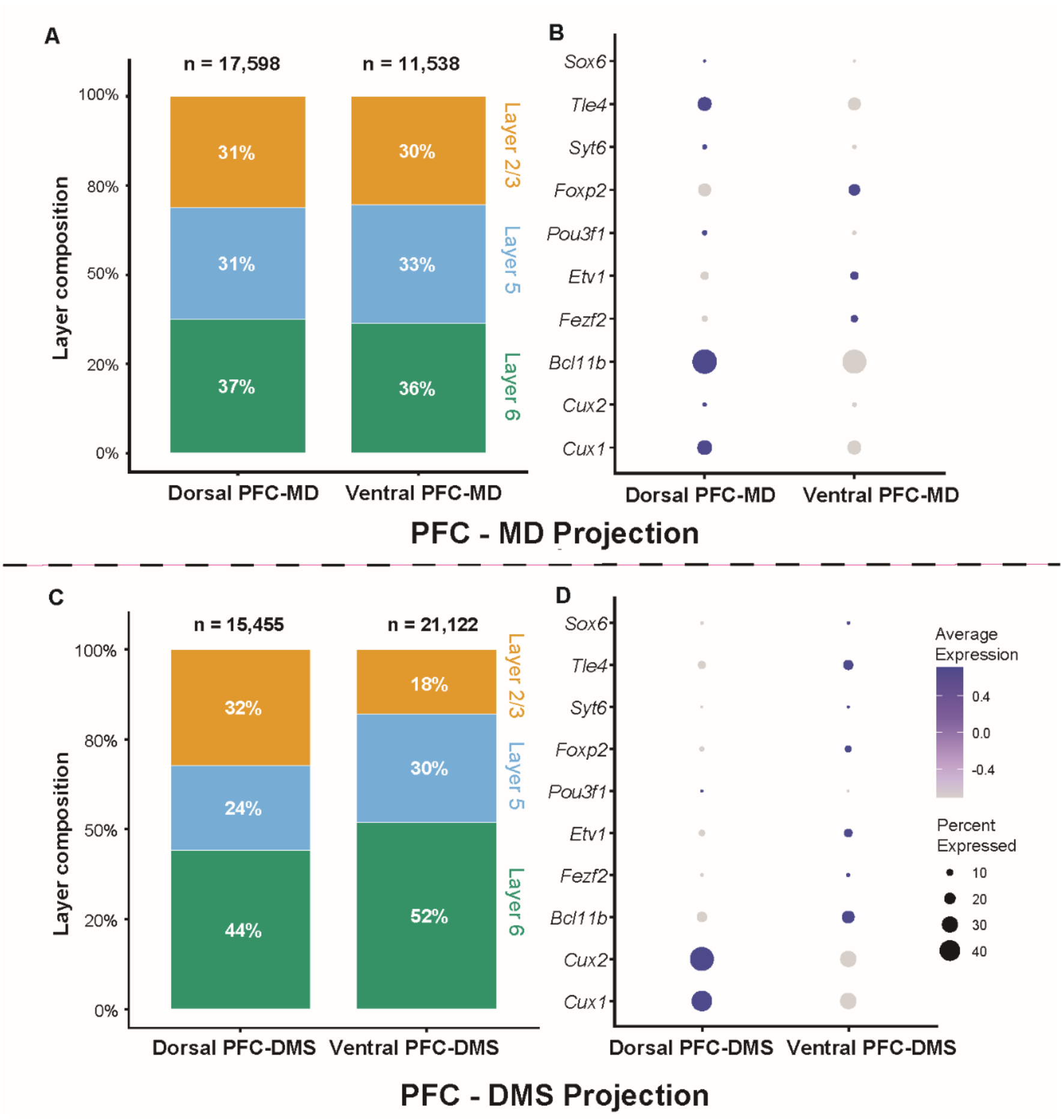
Laminar transcriptional signatures of PFC-MD and PFC-DMS projection neurons. **(A)** Proportions of transcriptionally assigned layer identities in dorsal and ventral PFC-MD neurons. **(B)** Dot plot showing the expression of layer-specific marker genes in dorsal and ventral PFC-MD neurons. **(C)** Proportions of transcriptionally assigned layer identities in dorsal and ventral PFC-DMS neurons. **(D)** Dot plot showing the expression of layer-specific marker genes in dorsal and ventral PFC-DMS neurons.

We next examined the laminar organization of PFC-DMS projection neurons. Compared with the dorsal subpopulation, ventral PFC-DMS neurons contained a higher fraction of deep-layer-associated identities (Layers V/VI: ∼82% vs. ∼68%) (Fig. 4, C). Consistently, the upper-layer markers *Cux1*/2 were more prominently expressed in dorsal PFC-DMS neurons, whereas multiple deep-layer markers, including *Bcl11b*, *Etv1*, *Tle4*, and *Foxp2*, showed stronger expression patterns in ventral PFC-DMS neurons (Fig. 4, D). At the cluster level, most clusters showed a high proportion of Layer V/VI-associated identities, whereas D1 and D5 showed greater representation of upper-layer-associated identities, accompanied by prominent expression of *Cux1*/2 (Fig. S4).

### Identification of dorsal–ventral-biased candidate genes in PFC projection neurons

To further characterize dorsal–ventral variations, we extended our analysis to the individual gene level. We performed pseudobulk differential gene expression analysis by aggregating gene counts within each biological sample, with biological samples treated as independent replicates. To identify candidate genes, we integrated the magnitude of differential expression with the proportion of expressing neurons and statistical support. Differential expression statistics for all genes are provided in Supplementary Table 1 for PFC-MD projection neurons and Supplementary Table 2 for PFC-DMS projection neurons. Candidate genes were further classified into Tier 1–3 and sparse strong-bias categories based on differential expression magnitude, differences in the proportion of expressing neurons, and statistical support (see Methods). We focused on Tier 1 candidates, which met the most stringent combination of these criteria (|log₂FC| ≥ log₂1.5, nominal P < 0.05, and |Δpct| ≥ 0.15; see Methods).

In PFC-MD projection neurons, Tier 1 candidates included 19 dorsal-biased and 4 ventral-biased genes (Fig. 5A). For visualization, genes with Gm or Rik symbols were omitted from the figure but retained in the complete gene-level results (Supplementary Table 1). Among the dorsal-biased candidates, several genes were related to neuronal signaling and connectivity, including *Slc24a2*, *Ephb1*, *Efna5*, and *Sdk2*(Castellani et al. 1998; Williams et al. 2003; Li et al. 2006; Krishnaswamy et al. 2015). For instance, *Slc24a2* encodes a neuronal Na+/K+/Ca²⁺ exchanger involved in calcium homeostasis(Li et al. 2006). Fewer candidates showed ventral-biased expression, these included *Cntnap5a*, *Tafa2*, and *Csmd3.* We then examined the Tier 1 candidate genes identified in PFC-DMS projection neurons (Fig. 5C). Among them, *Mgll*, *Fstl4*, *Cux2*, and *Kcnc2* showed dorsal-biased expression, by contrast, *Cntnap5a*, *Epha6*, *Mctp1*, *Nfib*, and *Tox* showed ventral-biased expression. *Cux2,* an upper-layer marker previously found to be enriched in PFC-DMS relative to PFC-MD neurons(Miškić et al. 2021; Ding et al. 2026), exhibited dorsal-biased expression within the PFC-DMS projection. This pattern was also consistent with our laminar analysis, in which dorsal PFC-DMS neurons showed a greater proportion of upper-layer identities than ventral PFC-DMS neurons. *Kcnc2* encodes Kv3.2 voltage-gated potassium channel and involved in neuronal excitability and rapid firing(Lau et al. 2000). Among ventral-biased candidates, *Cntnap5a*, which encodes a member of the neurexin superfamily, exhibited ventral-biased expression in both PFC-MD and PFC-DMS projection neurons(Traut et al. 2006). Complete gene-level results for dorsal–ventral differences in PFC-DMS projection neurons are provided in Supplementary Table 2.

**Fig. 5.**
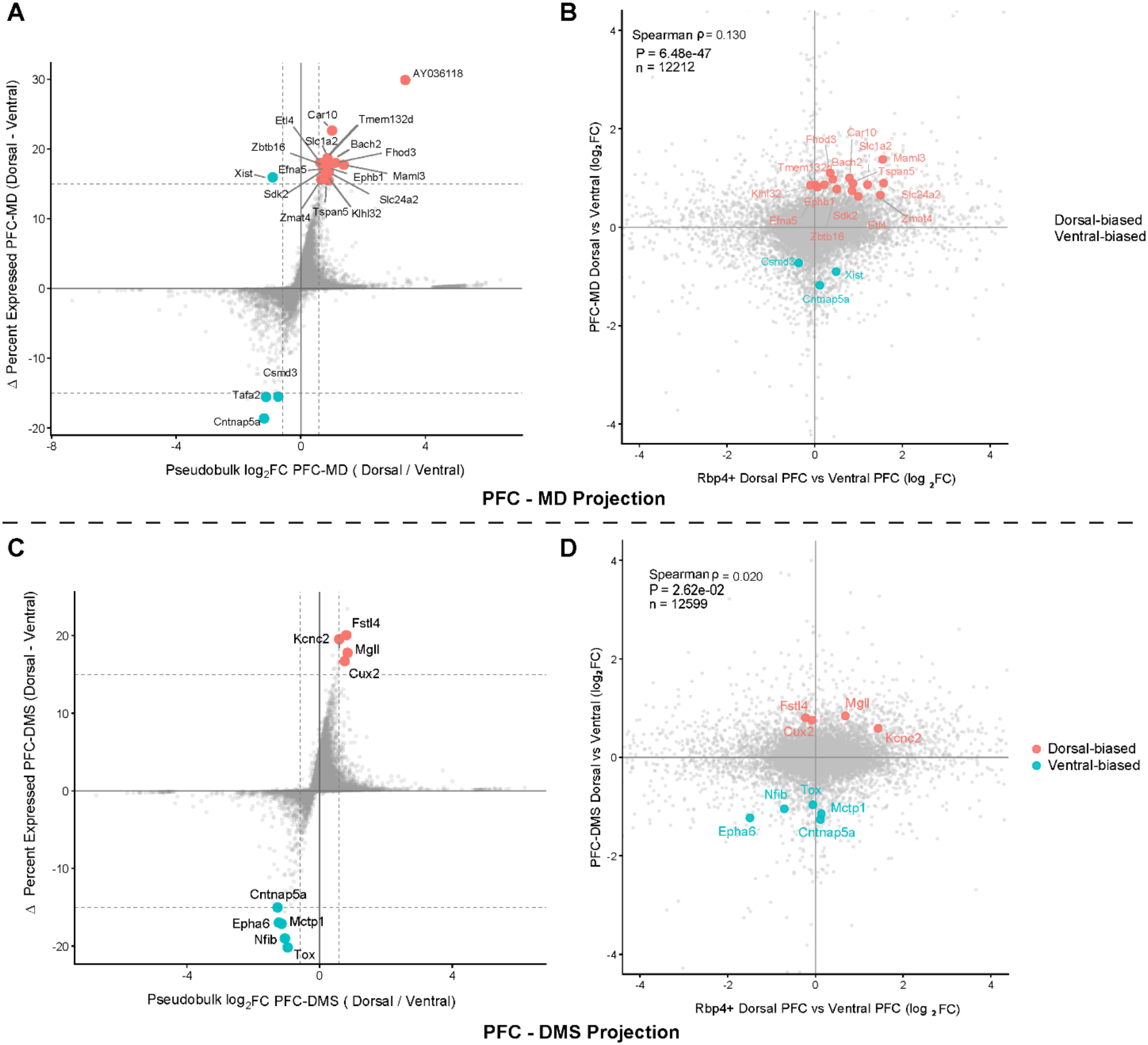
Dorsal–ventral transcriptional variation in PFC-MD and PFC-DMS projection neurons. **(A)** Pseudobulk analysis of dorsal–ventral gene expression differences in PFC-MD projection neurons. Each point represents a gene. Tier 1 candidate genes are highlighted and labeled. Dashed lines indicate the thresholds used for Tier 1 candidate selection. **(B)** Cross-dataset comparison of dorsal–ventral transcriptional differences between PFC-MD neurons and the Rbp4+ PFC dataset from Lui et al. Each point represents a gene shared between the two datasets. PFC-MD Tier 1 candidates with available expression estimates in the Lui et al. dataset are highlighted and labeled. Spearman’s correlation was calculated across all shared genes. **(C)** Pseudobulk analysis of dorsal–ventral gene expression differences in PFC-DMS projection neurons. Each point represents a gene. Tier 1 candidate genes are highlighted and labeled. Dashed lines indicate the thresholds used for Tier 1 candidate selection. **(D)** Cross-dataset comparison of dorsal–ventral transcriptional differences between PFC-DMS neurons and the Rbp4+ PFC dataset from Lui et al. Each point represents a gene shared between the two datasets. PFC-DMS Tier 1 candidates with available expression estimates in the Lui et al. dataset are highlighted and labeled. Spearman’s correlation was calculated across all shared genes.

To determine whether these dorsal–ventral transcriptional biases were restricted to individual projection-defined populations or reflected broader dorsal–ventral organization in the PFC, we compared our candidate genes with an independent dorsal–ventral PFC dataset. We reanalyzed the Rbp4+ PFC single-cell RNA-sequencing dataset from Lui et al.(Lui et al. 2021), applying the same pseudobulk differential expression framework to compare dPFC and vPFC populations. We then assessed genome-wide concordance in dorsal–ventral expression differences (log₂ fold changes) between each projection-defined population and the Lui et al. dataset, and highlighted Tier 1 candidate genes to examine their directional concordance (Fig. 5B and 5D). For PFC-MD projection neurons, genome-wide dorsal–ventral expression differences were modestly correlated with those in the Lui et al. dataset (Spearman’s ρ = 0.130, P = 6.48 × 10⁻⁴⁷, Fig. 5B). Among the 18 Tier 1 candidates with available estimates in the Lui et al. dataset, 15 (83%) showed concordant directions of dorsal–ventral variation, including *Slc24a2*, *Ephb1*, *Efna5*, and *Sdk2*. *Zmat4* and *Etl4* met the Tier1 criteria in both datasets (Supplementary Table 3). This directional concordance was higher than that expected from direction-matched random gene sets sampled from the transcriptome (mean expected concordance, 57.0%; empirical P = 0.017).

For PFC-DMS projection neurons, the genome-wide relationship was limited (Spearman’s ρ = 0.02, P = 0.03, Fig. 5D). Five of the 9 Tier 1 genes (55.6%) showed concordant directions of dorsal–ventral variation, comparable to the direction-matched transcriptome-wide background (mean expected concordance, 48.5%; empirical P = 0.462). *Kcnc2*, *Mgll*, *Epha6* and *Nfib* met the Tier1 criteria in both datasets, with *Kcnc2* and *Mgll* showing consistent dorsal biases and *Epha6* and *Nfib* showing consistent ventral biases (Supplementary Table 3). *Cntnap5a*, which showed ventral bias in both PFC-MD and PFC-DMS projection neurons, did not show a consistent ventral bias in the Lui et al. dataset. Together, these results reveal dorsal–ventral transcriptional biases within each projection-defined PFC population. These patterns partially overlap with broader dorsal–ventral organization in the PFC while also exhibiting projection-specific characteristics.

### Neurotransmitter-related gene expression across the dorsal–ventral PFC axis

Prefrontal cortical activity is shaped by neuromodulators, including dopamine, norepinephrine, acetylcholine, and serotonin. We therefore examined receptor genes associated with major neuromodulatory systems to determine whether their expression varied along the dorsal–ventral axis within each projection population. Average expression levels and the proportions of expressing cells were quantified across transcriptionally defined clusters. In PFC-MD neurons, dopamine receptor expression was preferentially associated with cluster M16 but was comparable between dorsal and ventral populations, indicating no pronounced dorsal–ventral bias (Fig. S5). Other receptor groups showed less pronounced cluster specificity. Noradrenergic and acetylcholine receptor expression showed modest dorsal tendencies across multiple clusters, whereas serotonergic receptor expression showed no consistent dorsal–ventral bias. In PFC-DMS neurons, dopamine receptor expression was also concentrated in specific clusters, particularly D17 and D18, with greater expression in the ventral population (Fig. S6). Muscarinic acetylcholine and noradrenergic receptor expression were broadly distributed across clusters but showed an overall dorsal tendency. Nicotinic acetylcholine and serotonergic receptor expression showed no consistent dorsal–ventral pattern. These findings indicate that neuromodulatory receptor expression is largely shared between dorsal and ventral neurons within each projection-defined population, with modest dorsal–ventral variation in selected receptor systems and clusters. Together, these data characterize broad similarities and some differences between dorsal and ventral PFC projections to MD and DMS.

## DISCUSSION

PFC heterogeneity reflects multiple organizational dimensions including dorsal-ventral anatomy, laminar specificity, and projection-specificity. Here, we investigated dorsal-ventral differences in PFC projections to MD and DMS. We report three main findings. First, dorsal and ventral PFC neurons within each projection pathway shared broadly similar transcriptional profiles but exhibited regional associated transcriptional differences. Second, dorsal and ventral PFC-DMS neurons differed in their layer-associated transcriptional profiles. Finally, we identified genes with dorsal-ventral expression bias such as *Slc24a2* in PFC-MD and *Cux2* in PFC-DMS, with some genes showing similar directional biases across the two populations, like *Cntnap5a*. Taken together, these findings illuminate projection-defined PFC populations and highlight dorsal-ventral transcriptional variation within PFC-MD and PFC-DMS populations.

Previous studies have suggested that dorsal and ventral PFC regions exhibit substantial transcriptional overlap(Lui et al. 2021). Our findings are consistent with this observation within projection-defined populations (Fig. 2C and Fig. 3C). We did find some differences in cluster composition, laminar composition, and in specific genes. Indeed, several clusters within both PFC-MD and PFC-DMS populations had dorsal or ventral biases. Notably, cluster D18 in PFC-DMS represented a relatively small population but was strongly enriched in the ventral region. A similar pattern was observed for cluster M16 in PFC-MD. Laminar composition analysis revealed that both clusters were predominantly associated with deep layer transcriptional profile. In addition, neurotransmitter receptor analysis showed that cluster D18 and M16 were enriched in dopamine receptor expression. Dopamine receptor related expression showed a ventral bias within the PFC-DMS population. Thus, these findings suggest that some dopamine receptor enriched neuronal populations may be preferentially represented in ventral PFC regions and exhibit deep layer associated transcriptional characteristics.

The dorsal-ventral axis, cortical layers, and projection targets represent three main dimensions of PFC circuit organization. These dimensions are closely interconnected. Previous studies have shown that different projection populations exhibited distinct laminar distributions(Gabbott et al. 2005). In our previous study, PFC-MD and PFC-DMS neurons showed different transcriptional layer profile, with PFC-DMS neurons showing a relatively higher proportion of upper layer associated neurons compared with PFC-MD neurons(Ding et al. 2026). This difference was accompanied by enrichment of the upper layer marker gene *Cux2* in PFC-DMS enriched clusters. In the present study, we further observed a greater proportion of upper layer associated neurons in dorsal than ventral PFC-DMS populations. Consistent with this observation, *Cux2* also exhibited dorsal-biased expression and was identified as a Tier1 candidate gene. These findings suggest that the dorsal-ventral organization is associated with laminar variation within PFC-DMS neurons but not PFC-MD neurons.

In differential gene expression analysis, we identified several Tier1 candidate genes exhibiting dorsal-ventral expression biases within both PFC-MD and PFC-DMS populations. Among the dorsal biased candidate gene in PFC-MD population, *Slc24a2* encodes a neuronal Na+/K+/Ca²⁺ exchanger involved in calcium homeostasis(Li et al. 2006), whereas *Ephb1*, *Efna5* and *Sdk2* have been implicated in axon guidance, neuronal recognition, and synaptic connectivity(Castellani et al. 1998; Williams et al. 2003; Krishnaswamy et al. 2015). In PFC-MD, we identified *Cntnap5a* as a ventral biased candidate. Interestingly, *Cntnap5a* was also identified as ventral biased candidate in PFC-DMS populations. This shared pattern suggests that despite the projection specific dorsal-ventral variation, some aspects of dorsal-ventral organization may also be conserved across different PFC projection pathways.

As we observed overlapping dorsal-ventral expression bias between PFC-MD and PFC-DMS populations, we further examine which those patterns are shared across PFC neuronal populations. We compared our findings with an independent transcriptomic dataset of dorsal and ventral PFC from Lui et al(Lui et al. 2021). However, *Cntnap5a*, which exhibited ventral biased expression in both PFC-MD and PFC-DMS, did not show a comparable bias in the Lui dataset. At both genome-wide and Tier1 candidate levels, PFC-MD showed greater concordance in dorsal-ventral expression patterns with the Lui dataset than did PFC-DMS. Notably, the Lui dataset primarily included Rbp4+ PFC neurons, which are enriched in deep cortical layers, limiting direct comparisons between datasets.

Our study has several limitations. First, we examined dorsal-ventral variations primarily at transcriptional level, making it difficult to establish a direct link between observed specialization and the functional dynamics of prefrontal circuits. Second, our analysis was limited to two projection-defined populations, PFC-MD and PFC-DMS, rather than the broader PFC neuronal population. Third, dorsal–ventral populations were defined by anatomical dissection, and specifics of our sample size or mouse strain may limit generalizability. Future studies could build on the candidate genes identified in dorsal and ventral subpopulations within each projection-defined population and investigate their potential contributions to functional specification.

In summary, our findings suggest that the dorsal–ventral axis represents an additional dimension of organization within projection-defined PFC populations. Our study highlights the multidimensional feature of PFC transcriptional diversity and provides a foundation for future studies linking anatomical organization, transcriptional characteristics and circuit function.

## Data Availability

The original single-nucleus RNA-sequencing dataset used in this study is available in the Gene Expression Omnibus (GEO) under accession GSE322712. Portions of this dataset were previously described in Ding et al. (2026). All dorsal-ventral analyses presented here were performed specifically for this study and are reported here for the first time. The processed data and analysis code supporting the dorsal–ventral analyses will be made publicly available on Zenodo by the time of journal publication.

The datasets, software, and analysis code used or generated in this study are listed in the Key Resource Table (Supplementary Table 4).

## Supporting information

Ding_Supplementary

## Funding

The original study that generated the single-nucleus RNA sequencing data was supported by NINDS (R01NS120987 to N.S.N.), the Fraternal Order of Eagles Neurodegeneration Fund, and the Athens Fund (Ding et al., 2026). The secondary analyses presented in this study were supported in part by Aligning Science Across Parkinson’s (ASAP-027191) through The Michael J. Fox Foundation for Parkinson’s Research (MJFF).

## Conflict of Interest

There are no conflicts of interest.

## Disclosure

Google gemini and ChatGPT were used to proofread text.

## Notes

https://www.ncbi.nlm.nih.gov/geo/query/acc.cgi?acc=GSE322712

### Competing Interest Statement

The authors have declared no competing interest.

