## Supplementary material for "Distinct transcriptional profiles of dorsal and ventral prefrontal projections to thalamus and striatum": Ding_Supplementary: Ding_Supplementary_BioRxiv.docx

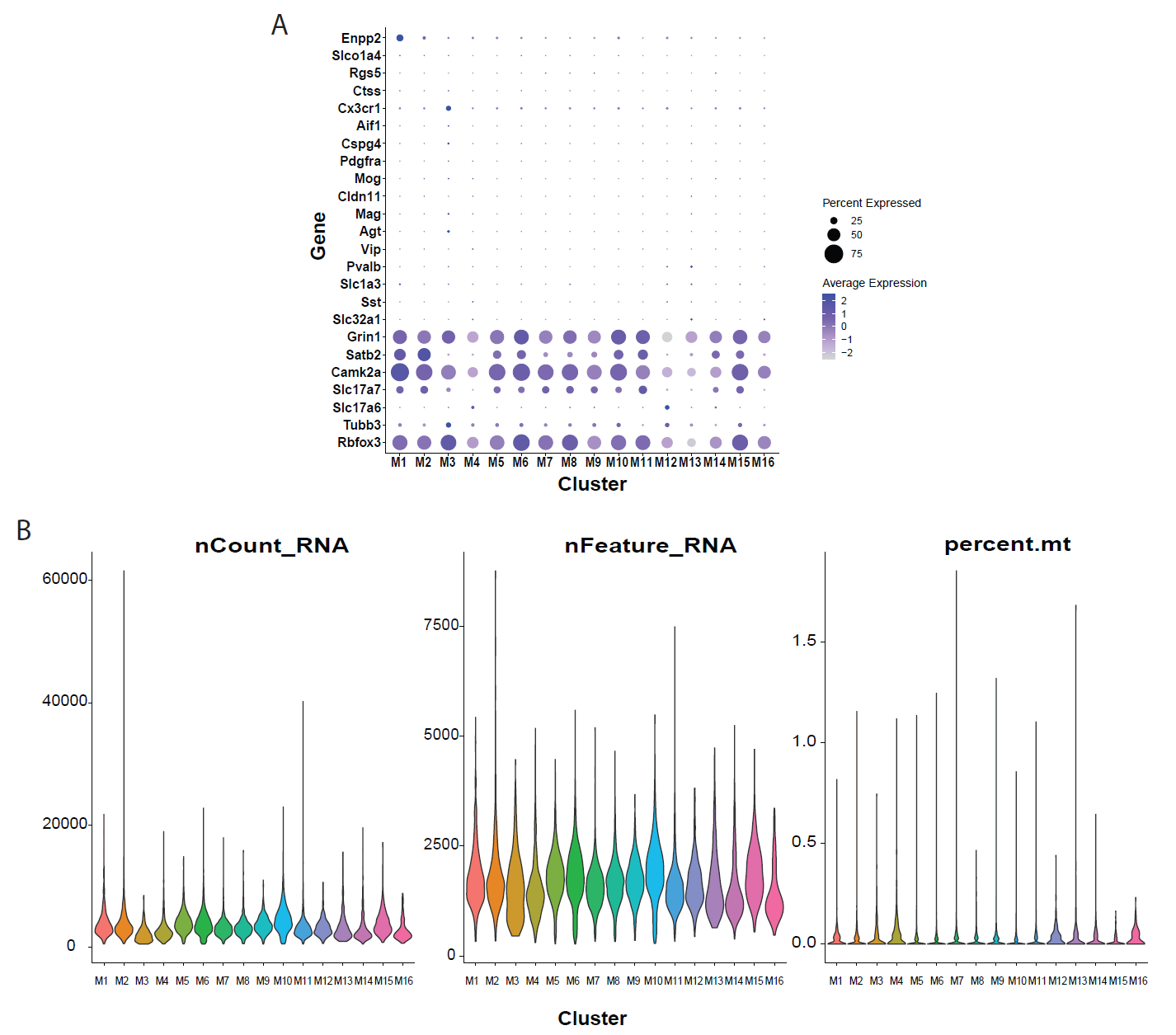

**Fig. S1. Quality control of snRNA-seq data from PFC-MD projection neurons.**

**(A)** Dot plot showing the expression of canonical neuronal marker genes across clusters.

**(B)** Violin plots showing snRNA-seq quality-control metrics across clusters, including total RNA counts (nCount_RNA), number of detected genes (nFeature_RNA), and percentage of mitochondrial transcripts (percent.mt).

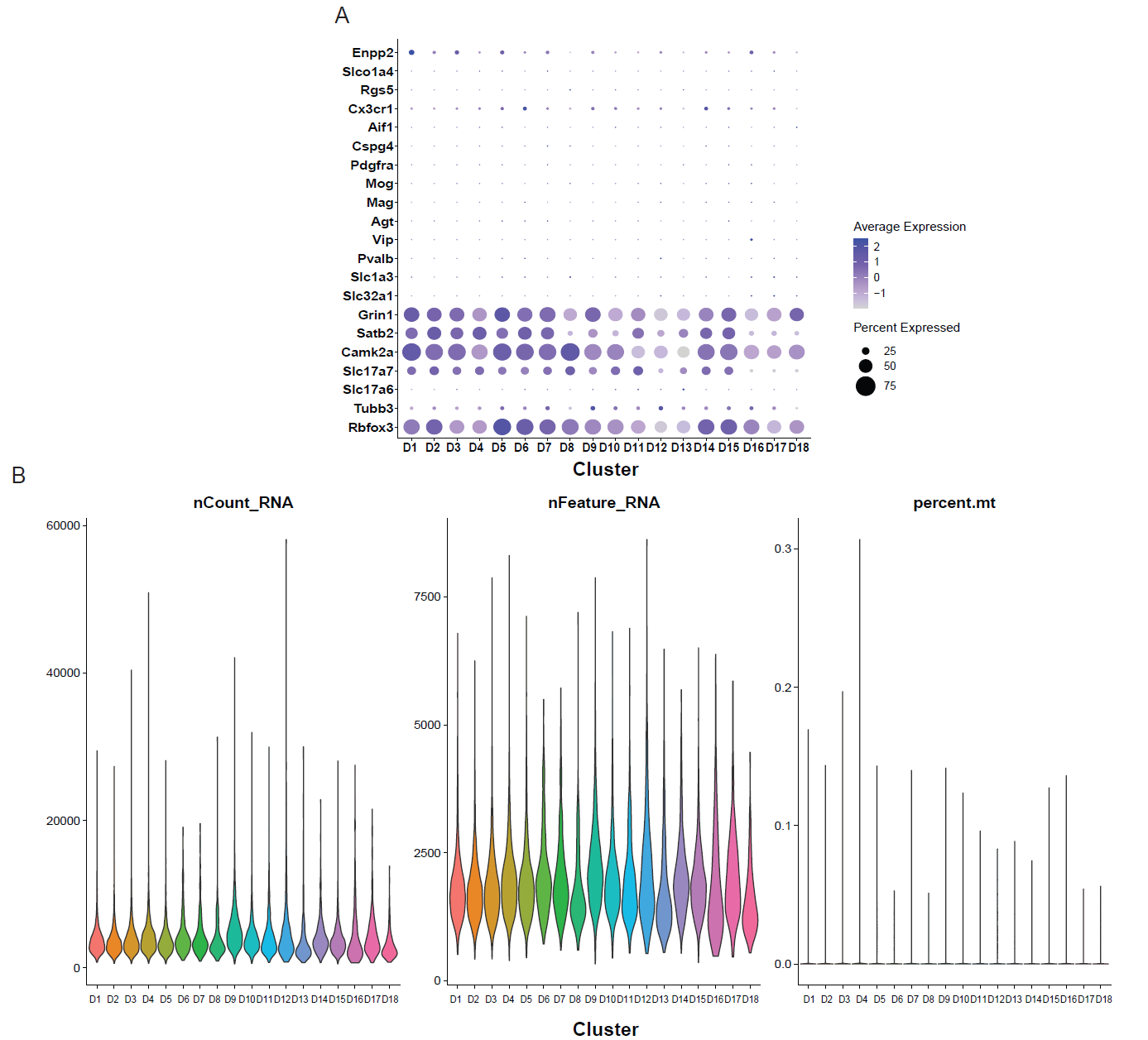

**Fig. S2. Quality control of snRNA-seq data from PFC-DMS projection neurons.**

**(A)** Dot plot showing the expression of canonical neuronal marker genes across clusters.

**(B)** Violin plots showing snRNA-seq quality-control metrics across clusters, including total RNA counts (nCount_RNA), number of detected genes (nFeature_RNA), and percentage of mitochondrial transcripts (percent.mt).

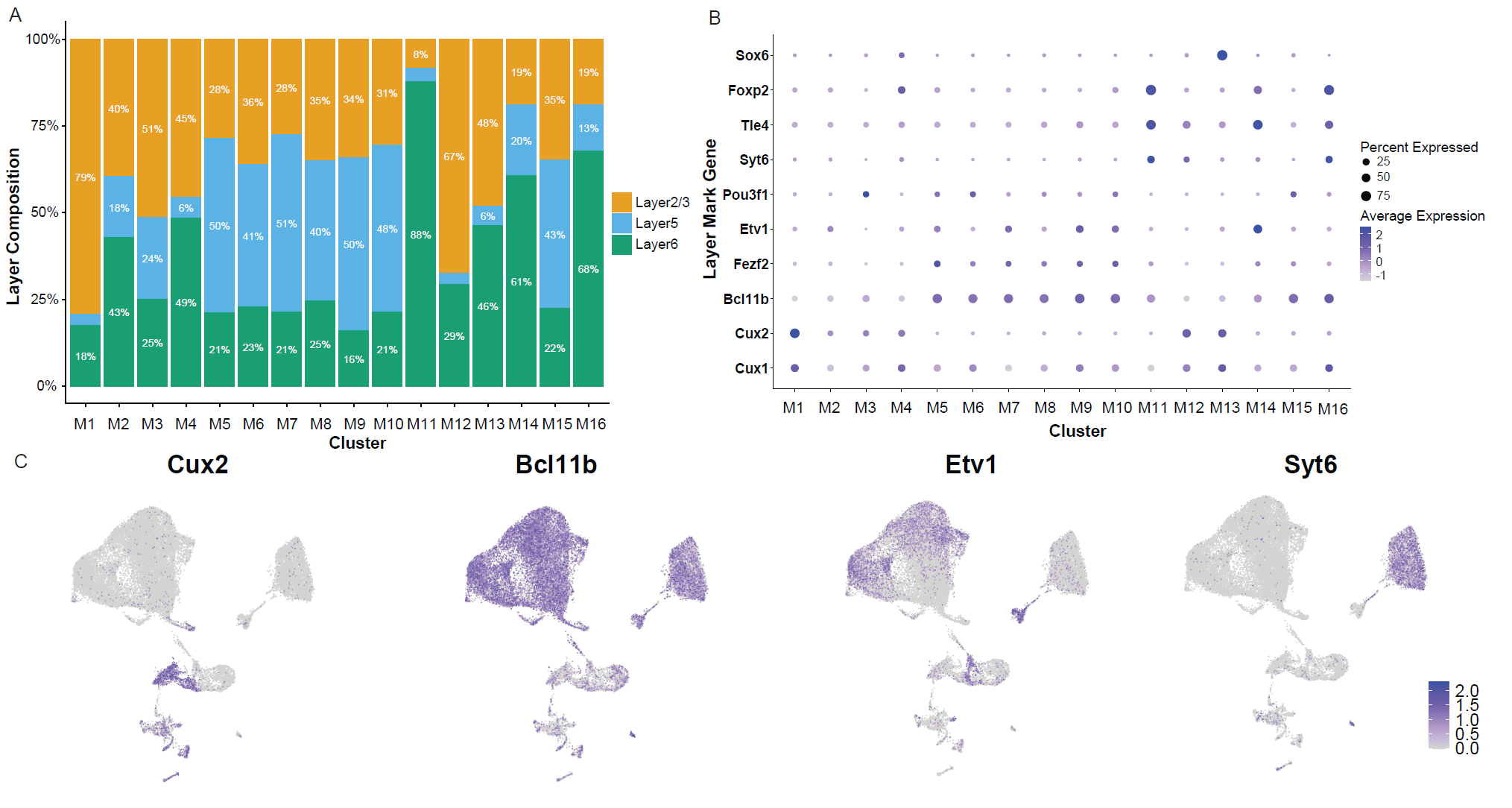

**Fig. S3. Laminar characterization of individual clusters in PFC-MD projection neurons.
(A)** Proportions of transcriptionally assigned layer identities within each cluster.
**(B)** Dot plot showing the expression of cortical layer marker genes across clusters.

**(C)** Feature plots showing expression patterns for the representative layer markers (*Cux2*, *Bcl11b*, *Etv1*, *Syt6*).

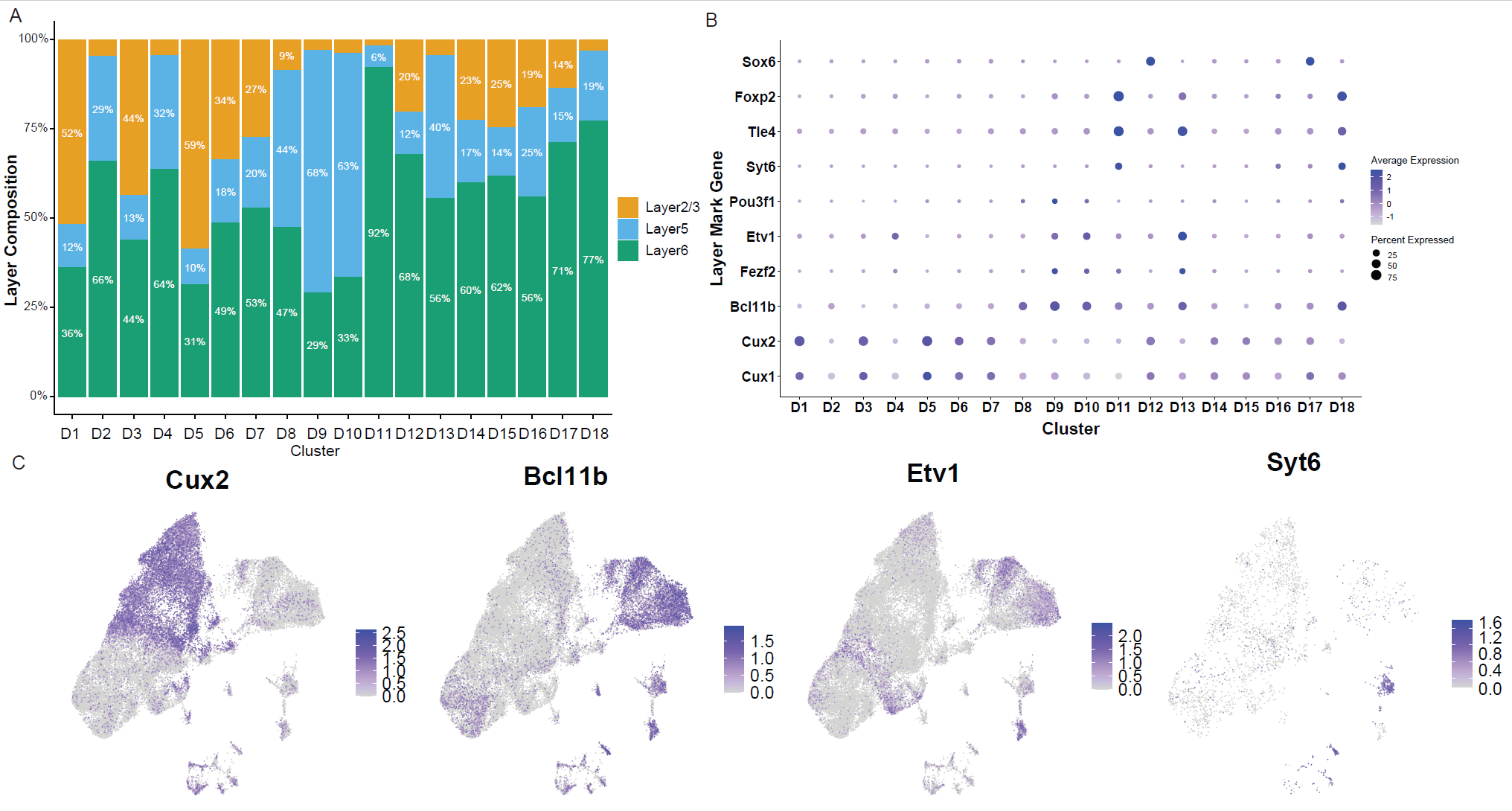

**Fig. S4. Laminar characterization of individual clusters in PFC-DMS projection neurons.
(A)** Proportions of transcriptionally assigned layer identities within each cluster.
**(B)** Dot plot showing the expression of cortical layer marker genes across clusters.

**(C)** Feature plots showing expression patterns for the representative layer markers (*Cux2*, *Bcl11b*, *Etv1*, *Syt6*).

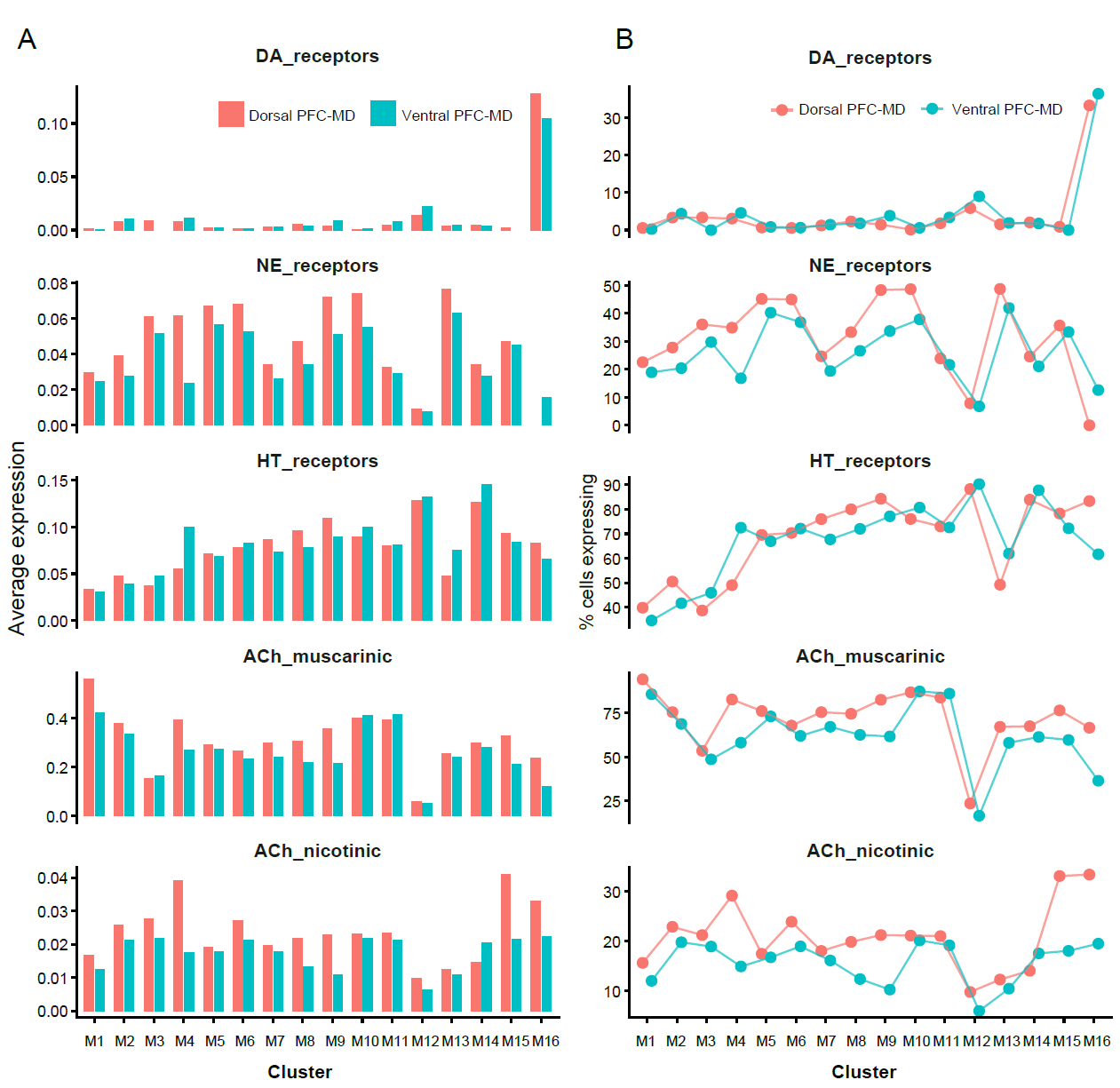

**Fig. S5. Neurotransmitter receptor expression across clusters in dorsal and ventral PFC-MD projection neurons.**

**(A)** Average expression of receptor markers within individual clusters, shown separately for dorsal and ventral PFC-MD populations.
**(B)** Percentage of cells expressing receptor markers within individual clusters, shown separately for dorsal and ventral PFC-MD populations.

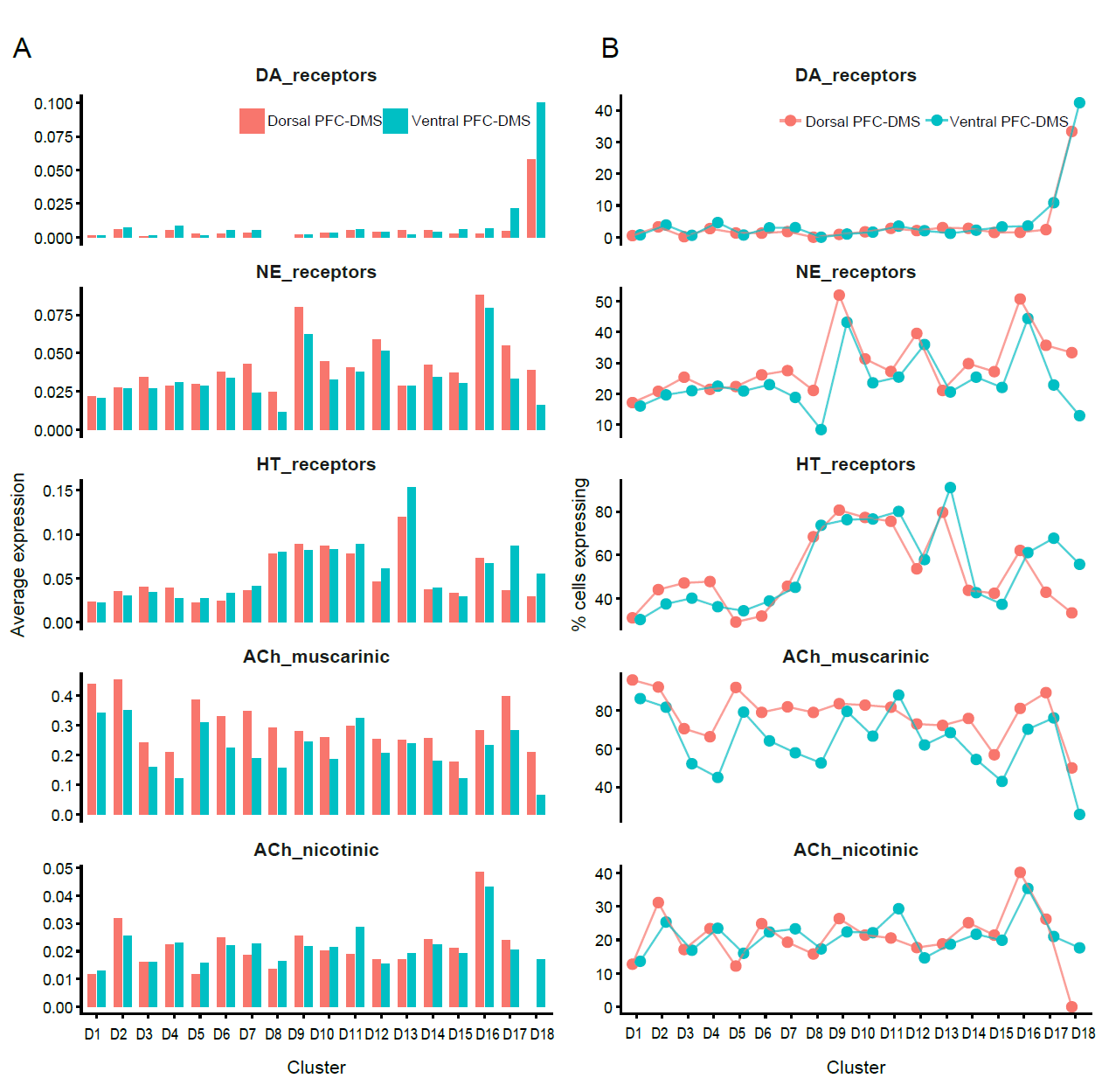

**Fig. S6. Neurotransmitter receptor expression across clusters in dorsal and ventral PFC-DMS projection neurons.**

**(A)** Average expression of receptor markers within individual clusters, shown separately for dorsal and ventral PFC-DMS populations.
**(B)** Percentage of cells expressing receptor markers within individual clusters, shown separately for dorsal and ventral PFC-DMS populations.

**Supplementary Table 4. Key Resource Table**

| Resource Type | Resource Name | Source | Identifier | New/  Reuse |
| --- | --- | --- | --- | --- |
| Dataset | | | | |
| Dataset | Projection-defined PFC  snRNA-seq dataset | Ding et al. (2026)  /GEO | GSE322712 | Reuse |
| Dataset | Rbp4⁺ PFC single-cell  RNA-seq dataset | Lui et al. (2021)  /GEO | GSE161936 | Reuse |
| Software | | | | |
| Software | R | R foundation for  Statistical Computing | v4.5.1 | Reuse |
| Software | Seurat | SatijiLab | v5.5.1 | Reuse |
| Software | Cell Ranger | 10x Genomics | v7.2.0 | Reuse |
| Software | CellBender | Broad Institue  (GitHub) | v0.2.0 | Reuse |
| Software | limma | Bioconductor | v3.66.0 | Reuse |
| Reference genome | Mouse  reference genome | 10x Genomics | mm10-2020-A | Reuse |
| Analysis code | Dorsal–ventral analysis  and figure-generation scripts | Zenodo | Available  by publication | New |
| Processed data | Dorsal–ventral analysis  inputs and results | Zenodo | Available  by publication | New |
| Experiment mice and materials | | | | |
| Mouse | H2B-TRAP mice | Jon Resch laboratory,  University of Iowa/  The Jackson Laboratory | Jax #029789 | Reuse |
| Mouse | C57BL/6J mice | The Jackson Laboratory | Jax #000664 | Reuse |
| Viral vectors | pENN.AAV.hSyn.Cre.WPRE.hGH | Addgene | 105553-AAVrg | Reuse |
